# Climatic gradients and landscape heterogeneity shape variation in *Anopheles* mosquito assemblage structure across Tanzania

**DOI:** 10.64898/2026.12.10.772853

**Authors:** Maneno E. Baravuga, Petra Korlević, Marilou M. Boddé, Alex Makunin, Henrik Salje, Gerry F. Killeen, Luca Nelli, Heather M. Ferguson, Mara K. N. Lawniczak, Nicodem J. Govella

## Abstract

**Context:** *Anopheles* species differ in their contribution to malaria transmission, making assemblage composition relevant to surveillance. However, environmental and spatial contributions to assemblage variation remain unclear across scales.

**Objectives:** We characterised assemblage structure, examined environmental associations among and within villages, assessed independent and shared environmental and spatial contributions, and compared taxon-specific responses.

**Methods:** We analysed 7,580 molecularly identified mosquitoes (17 taxa) from 442 sampling points in 24 villages, one per district, across mainland Tanzania (2020–2023). We evaluated whether sampling points formed distinct environmental clusters and characterised diversity and dominance. Community and taxon analyses related composition, occurrence and abundance where present to climate, land cover and cattle and goat densities; variation partitioning separated environmental, spatial and sampling-context contributions.

**Results:** The study area spanned six environmental strata, from semi-arid inland to humid coastal and lakeshore settings. Observed richness ranged from 1 to 12 taxa per village. Assemblage dissimilarity was dominated by taxonomic turnover (77% of Sørensen dissimilarity) and reciprocal abundance differences (balanced abundance variation: 68% of Bray–Curtis dissimilarity). Environmental conditions, space and sampling context accounted for 33.3% of compositional variation, with unique contributions of 15.9% from environment and 2.5% from space. Climate was the only environmental domain significantly associated with composition among villages. Within villages, only livestock density was significantly associated, accounting for 0.3%. In ordination, for example, *An. arabiensis* dominance aligned with drier, precipitation-seasonal conditions, whereas *An. gambiae* s.s. and *An. funestus* s.s. aligned with humid conditions. The latter two showed contrasting alignments with built-up and tree–shrub cover, respectively. Climate contributed the largest share of explained occurrence variation in most modelled taxa, including *An. pharoensis*, whereas land cover predominated in others, including *An. rivulorum*. Where present, *An. arabiensis* abundance was positively associated with cattle density.

**Conclusions:** *Anopheles* assemblages show broad climatic organisation, within which individual taxa have distinct environmental associations. Climatic similarity therefore need not imply similar land-cover associations or abundance patterns among vectors. Integrating community and taxon perspectives supports incorporating climatic stratification into surveillance planning, with sites distributed across contrasting climatic settings and selected within each setting to represent variation in land cover and the types and availability of alternative hosts.

## Introduction

Malaria transmission is sustained not by a single uniform vector system but by geographically heterogeneous assemblages of *Anopheles* species whose composition, dominance and bionomic traits vary across ecological settings, shaping local transmission dynamics (Ferguson et al. 2010; Sinka et al. 2010; Mwangangi et al. 2013; Cross et al. 2022). These assemblages can shift when dominant taxa decline following control interventions (Qureshi and Connolly 2021), land-use change (Kweka et al. 2015, 2016), or climatic shifts (Mordecai et al. 2020; Ferguson and Govella 2023; de Souza and Weaver 2024; van der Deure et al. 2025), allowing other taxa to become relatively more prominent. In some settings, such declines have also coincided with increases in the abundance of other taxa, suggesting potential competitive release (Bayoh et al. 2010; Russell et al. 2011; Sougoufara et al. 2016; Qureshi and Connolly 2021). Although experimental studies demonstrate interspecific competition among *Anopheles* larvae (Schneider et al. 2000; Koenraadt and Takken 2003; Koenraadt et al. 2004; Kirby and Lindsay 2009; Paaijmans et al. 2009), and recent field observations from southern Tanzania have revealed negative abundance associations between *An. arabiensis* and *An. quadriannulatus* (Walsh et al. 2026), the extent to which competition contributes to variation in natural assemblages, relative to environmental differences, remains uncertain (Qureshi and Connolly 2021). Climatic gradients and variation in land cover and local habitat conditions can themselves favour different taxa, shaping their occurrence, relative abundance and dominance across landscapes (Lindsay et al. 1998; Kelly-Hope et al. 2009; Sinka et al. 2010; Cross et al. 2022). Yet routine entomological surveillance rarely combines broad geographic coverage with sufficient local resolution to establish how whole *Anopheles* assemblages vary across environmental gradients and spatial scales (Kyalo et al. 2017; Coulibaly et al. 2023).

The epidemiological consequences of changes in *Anopheles* assemblages depend on which taxa persist, increase in abundance or become relatively dominant, as well as their transmission potential and bionomic traits (Mwangangi et al. 2013; Msugupakulya et al. 2023). Under intervention pressure, species whose biting or resting behaviours reduce exposure to existing control measures may continue to sustain transmission and account for a greater share of residual transmission (Killeen 2014; Sherrard-Smith et al. 2019), whereas increased representation of taxa with limited transmission potential may not translate into a corresponding increase in malaria transmission (Qureshi and Connolly 2021; Msugupakulya et al. 2023). Characterising variation in assemblage composition and dominance across ecological settings therefore provides an important baseline for identifying where community change may alter the relative contributions of primary and secondary vectors (Mwangangi et al. 2013; Msugupakulya et al. 2023), while guiding subsequent studies that directly quantify species-specific transmission and intervention effectiveness (Matowo et al. 2023; Msugupakulya et al. 2023).

Understanding this variation requires a multiscale community-ecology approach, as environmental factors associated with *Anopheles* occurrence and abundance operate across different spatial scales (Moffett et al. 2007; Kulkarni et al. 2010). Broad climatic gradients can shape species distributions, while variation in habitat and land cover can further differentiate local occurrence and assemblage composition (Hardy et al. 2013). Variation in host availability, including livestock, may introduce additional heterogeneity, particularly where taxa differ in their host-feeding preferences (Killeen et al. 2001). For example, on the slopes of Mount Kilimanjaro, changes in temperature, vegetation and land cover over a decade coincided with a contraction of the predicted distribution of *An. arabiensis* at lower elevations and an expansion into highland areas (Kulkarni et al. 2016), while within Misungwi district near Lake Victoria, differences in rainfall coincided with marked variation in *Anopheles* species composition and abundance among sampling clusters, potentially reflecting differences in aquatic breeding habitats (Matowo et al. 2021).

These contrasting examples highlight the value of nested sampling designs that distinguish variation among and within localities, particularly where climatic gradients are expressed primarily at broader extents while habitat and land-cover conditions vary more locally. Such designs can help identify the spatial scales at which environmental associations with *Anopheles* assemblages are most evident. Community-ecological analyses can then distinguish the nature of assemblage differences, including taxon turnover and nestedness-resultant dissimilarity (Baselga 2010), as well as balanced variation in abundance and abundance gradients (Baselga 2013). Joint species distribution models can further characterise taxon-specific responses to environmental gradients and estimate residual associations among taxa after accounting for measured environmental conditions (Golding et al. 2015; Warton et al. 2015; Ovaskainen et al. 2017). Spatial structure adds another dimension, as assemblage similarity may vary with geographic separation in ways not fully explained by measured environmental conditions (Borcard et al. 1992; Dray et al. 2006). Such patterns may arise from mosquito dispersal over short distances (Costantini et al. 1996; Takken et al. 1998; Midega et al. 2007), wind-assisted movement over longer distances (Huestis et al. 2019), or the spatial arrangement of habitats, settlements and other unmeasured ecological conditions. Although spatial analyses cannot distinguish among these mechanisms, they can help partition assemblage variation into environmental, spatial and shared components without attributing the spatial component to any particular process (Peres-Neto et al. 2006; Smith and Lundholm 2010).

Against this background, mainland Tanzania provides a particularly informative setting for examining multiscale variation in *Anopheles* assemblages, as its large geographic extent encompasses pronounced climatic, ecological and land-cover gradients across which vector surveillance and control must operate. Using national-scale entomological surveillance, we investigated how assemblage composition and relative dominance vary across environmental gradients and spatial scales. Specifically, we examined associations with climate, land cover and livestock density among villages and among sampling points within villages; assessed how assemblage similarity changes with geographic separation; and determined how much variation is associated with measured environmental conditions, spatial structure and their shared component. We further examined the relative contributions of taxon turnover and nestedness-resultant dissimilarity to differences in assemblage composition, and of balanced abundance variation and abundance gradients to differences in abundance structure. At the taxon level, we assessed environmental associations with occurrence and abundance where present, together with residual associations among taxa after accounting for measured environmental conditions. By integrating community-ecological, spatial and joint species analyses, we sought to clarify how broad environmental gradients and local ecological heterogeneity relate to assemblage composition, vector dominance and taxon-specific abundance, providing an ecological basis for adapting surveillance across heterogeneous landscapes.

## Methods

### Research design and mosquito collection

Entomological samples analysed in this study were collected between December 2020 and December 2023 from 25 districts spanning ecologically contrasting areas of mainland Tanzania (Fig. 1). The 25 districts were distributed across mainland Tanzania, encompassing a broad range of climatic conditions and heterogeneous landscape settings (Baravuga et al. 2026b). Sampling followed a rolling cross-sectional design (Baravuga et al. 2026b). Because *Anopheles* taxa differ in host-seeking, resting and indoor–outdoor behaviours, three complementary collection methods were used to broaden representation of these behavioural contexts. At each visit, four household locations per sub-village were sampled using Mosquito Electrocuting Traps (METs) (Githu et al. 2022), with one trap indoors and one immediately outdoors from 18:00 to 07:00, followed by indoor aspiration from 06:00 to 07:00 using backpack aspirators (Maia et al. 2011). Two additional outdoor barrier-screen locations were sampled overnight, with mosquitoes collected during early-evening, night and pre-dawn periods (Githu et al. 2022). These four households and two barrier-screen locations yielded six spatially distinct geocoded sampling points per sub-village per visit. Sampling coordinates differed across the three visits, producing up to 1,350 sampling points (25 districts × 1 village × 3 sub-villages × 6 points × 3 visits), with visits distributed across wet and dry conditions. Full details of trap deployment, sampling frequency and the surveillance design are provided elsewhere (Baravuga et al. 2026b).

**Fig. 1.**
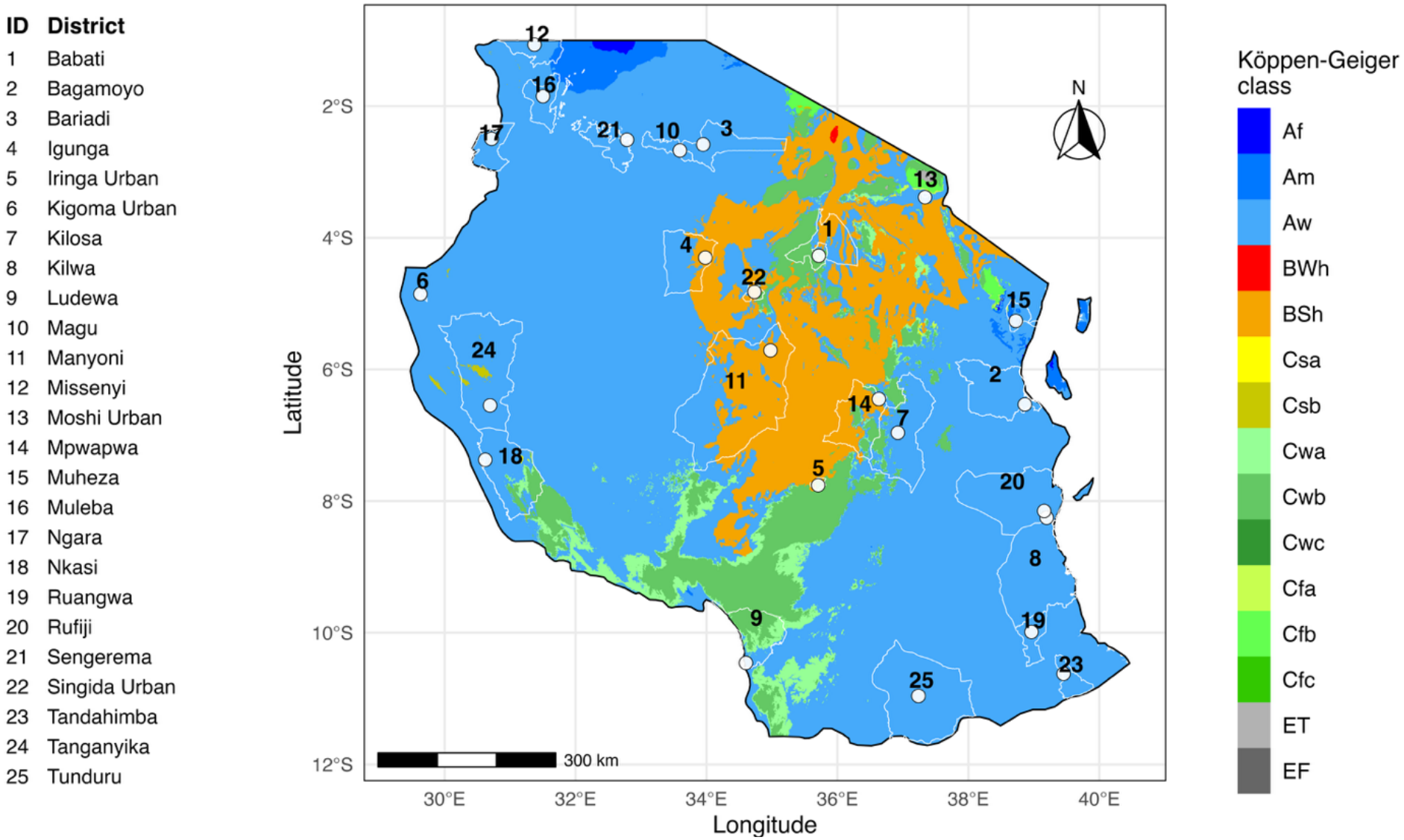
Study area and Köppen–Geiger climate classification. White circles indicate sampling-ward centroids across 25 districts; numbers identify districts listed in the left-hand key. Background colours show the Köppen–Geiger climate classification (Beck et al. 2018). Classes comprise tropical climates (Af, rainforest; Am, monsoon; Aw, savanna), arid climates (BWh, hot desert; BSh, hot semi-arid), temperate climates with dry summers (Csa, hot summer; Csb, warm summer), temperate climates with dry winters (Cwa, hot summer; Cwb, warm summer; Cwc, cold summer), temperate climates without a dry season (Cfa, hot summer; Cfb, warm summer; Cfc, cold summer), and polar climates (ET, tundra; EF, ice cap). White lines delineate the mapped study districts using GADM administrative level-2 boundaries.

### Morphological and molecular species identification

After collection, *Anopheles* mosquitoes were morphologically identified to species or species-complex/group level using standard taxonomic keys (Gillies and Coetzee 1987; Coetzee 2020) and stored individually in Eppendorf tubes containing silica gel. A subset of specimens identified morphologically as *An. gambiae* s.l. or *An. funestus* s.l. was analysed using species-specific PCR assays (Scott et al. 1993; Koekemoer et al. 2002; Cohuet et al. 2003; Wilkins et al. 2006). A separate set of specimens was processed using the ANOSPP-NNoVAE protocol (Korlević et al. 2021; Boddé et al. 2022, 2024; Makunin et al. 2022) and Post-NNoVAE species assignment (Baravuga et al. 2026a). For the assemblage analyses, only specimens with successful molecular assignment were retained. Taxa were included at species level where molecular data provided unambiguous species identification, while two taxa were retained at group level where molecular resolution supported group-level but not finer species-level assignment. Specimens with failed, missing, or ambiguous molecular assignments were excluded from the community matrix. Thus, all taxa included in the assemblage analyses were molecularly confirmed, either to species level or, for two taxa, to molecularly supported group level.

### Environmental and ecological data collection

Environmental and ecological covariates were assembled from publicly available spatial datasets to characterise climatic, land-cover, human-settlement and livestock conditions at georeferenced *Anopheles* sampling points across Tanzania. Candidate variables were selected to represent ecological gradients previously associated with *Anopheles* occurrence, abundance and species distribution (Kulkarni et al. 2010; Sinka et al. 2010; Parham et al. 2012; Mayagaya et al. 2015). Bioclimatic covariates were obtained from CHELSA (v2.1, 1981–2010 climatologies) at approximately 1-km resolution and represented long-term climatic conditions rather than weather at the time of mosquito collection (Karger et al. 2017). Land-cover covariates were obtained from the Copernicus Global Land Service 100-m products (Buchhorn et al. 2020), human population density from the WorldPop constrained, UN-adjusted 2023 population estimates (R2025A v1) at approximately 1-km resolution (Bondarenko et al. 2025), and cattle and goat densities from the Global Pasture Watch at approximately 1-km resolution (Parente et al. 2026). Cattle and goat densities were strongly right-skewed and were log(x + 1)-transformed prior to analysis to limit the leverage of a small number of high-density sites (Zuur et al. 2010). Raster covariates were extracted as the value of the cell containing each sampling point. All covariates were represented at approximately 1-km resolution, consistent with reported *Anopheles* dispersal distances (Service 1993; Costantini et al. 1996; Takken et al. 1998; Epopa et al. 2017; Ntabaliba et al. 2023), and providing a common spatial support across data sources. Covariate definitions, units, ecological rationale and use in each analysis are summarised in Table S1 (Tables S1–S4 are provided in Online Resource 1).

Continuous predictors were screened in two stages before regression-based community analyses. First, pairwise Pearson correlations were examined among predictors, with |r| > 0.7 taken as the threshold for substantial collinearity. For variables exceeding this threshold, removal was based on redundancy and ecological interpretability. Second, variance inflation factors were examined, with values equal to or above 10 taken to indicate severe multicollinearity (Zuur et al. 2010; Dormann et al. 2013). Collection season, collection method, sampling round and field-recorded livestock presence were treated separately as categorical sampling-context variables and were not included in this continuous-predictor screening. Screening retained 13 predictors for regression-based community analyses: six climatic, five land-cover and two livestock-density variables.

### Statistical analysis

Mosquitoes were sampled across 25 districts of mainland Tanzania, but *Anopheles* were recorded in only 24, with none collected in Iringa Urban. Following molecular quality control and contamination filtering, the starting dataset comprised 7,593 mosquitoes assigned to the 17 retained taxa (Baravuga et al. 2026a). Thirteen specimens were excluded because their sampling locations could not be reliably matched to environmental covariates. The final dataset comprised 7,580 mosquitoes from 442 georeferenced, catch-positive sampling points nested within 24 villages (one per district). We constructed sampling point × taxon abundance and presence–absence matrices linked to environmental and sampling metadata. Analyses distinguished two observational levels: among villages, representing broad geographic differentiation, and within villages, representing local variation among sampling points. To account for the hierarchical sampling design, among-village tests treated villages as exchangeable units, whereas within-village tests restricted permutations to sampling points within their respective villages. All statistical analyses and visualisations were conducted in R version 4.6.1.

### Environmental heterogeneity and geographic patterns of diversity

We characterised environmental heterogeneity using principal component analysis (PCA) of 15 centred and standardised climatic, topographic and land-cover variables. Components exceeding the broken-stick expectation (Jackson 1993) defined the candidate clustering spaces, and k-means clustering was compared between nested spaces (PC1–PC3 and PC1–PC2). In each space, the number of clusters was selected as the largest partition for which every cluster achieved a bootstrap Jaccard stability of at least 0.75 (Hennig 2007) and prediction strength exceeded 0.80 (Tibshirani and Walther 2005); the space supporting the largest such partition was retained. Geographic variation in assemblages was characterised using village-pooled catches, from which we calculated taxon composition, observed richness, Shannon diversity, Pielou evenness and Berger–Parker dominance (Oksanen et al. 2026). Village-level composition and diversity metrics were mapped onto their corresponding district polygons (GADM v4.1) for visualisation only, as one village was sampled per district.

### Environmental associations with assemblage composition

We assessed associations between assemblage composition and three environmental domains: climate (annual mean temperature, mean diurnal range, temperature seasonality, annual precipitation, precipitation seasonality and annual mean relative humidity), land cover (proportional tree, shrub, cropland, built-up and bare-ground cover) and livestock density (cattle and goat densities). Associations were tested using permutational multivariate analysis of variance (PERMANOVA) on Bray–Curtis dissimilarities of sampling-point relative abundances, conditioned on collection method (Anderson 2001). Each domain was tested among and within villages using 9,999 permutations. Among villages, predictor values were averaged within villages, and village-level predictor residuals were reassigned among villages while assemblage observations remained fixed. Within villages, village identity was conditioned out and permutations were restricted to sampling points within villages. Among-village effect sizes were expressed as partial R² corrected by the mean under the village-permutation null, whereas within-village effects were summarised using adjusted R².

As a complementary village-level analysis (n = 24), we fitted redundancy analysis (RDA) to village-pooled, Hellinger-transformed assemblages, conditioned on village-level proportions of collection methods. Village-level permutations were used to evaluate environmental associations and whether broad-scale spatial structure explained assemblage variation beyond climate. Effect sizes were reported as adjusted R² (Peres-Neto et al. 2006). Assemblage gradients were visualised using PCA of Hellinger-transformed abundances (Legendre and Gallagher 2001), with environmental vectors fitted post hoc using *envfit*.

### Assemblage differentiation across environmental and geographic gradients

To characterise assemblage differentiation, we decomposed pairwise Sørensen dissimilarity from presence–absence data into turnover and nestedness-resultant components (Baselga 2010), and Bray–Curtis dissimilarity of counts into balanced-variation and abundance-gradient components (Baselga 2013), using *betapart*. These components were interpreted descriptively (Baselga and Orme 2012). Geographic distance-decay patterns were characterised using Bray–Curtis similarity of log(x + 1)-transformed catches, summarised separately for within- and between-village pairs across ten predefined distance classes. Uncertainty was estimated using 9,999 village-level bootstrap replicates, with 95% confidence intervals calculated from the bootstrap distributions.

Spatial structure was characterised using principal coordinates of neighbour matrices (PCNM) derived from pairwise geodesic distances among sampling locations (Borcard and Legendre 2002; Dray et al. 2006). Among villages, the three broadest positive spatial eigenfunctions derived from village centroids were specified in advance and tested by village-level permutation. Within villages, sampling-point PCNMs were assessed after conditioning on village identity, with permutations restricted within villages. We then partitioned variation in Hellinger-transformed assemblages among measured environmental conditions, broad-scale spatial structure represented by the three village-centroid PCNMs, and sampling context (collection season, sampling round, collection method and trap-level livestock presence) using RDA and adjusted R² (Peres-Neto et al. 2006). Partitioned fractions were interpreted descriptively, with inference based on the corresponding village-controlled tests.

Compositional differentiation along environmental gradients and geographic distance was further examined using generalised dissimilarity modelling (GDM) of Bray–Curtis dissimilarities calculated from village-pooled relative abundances (Ferrier et al. 2007). The model included geographic distance and the predictors from the three environmental domains, represented by village means. Model significance and predictor importance were evaluated using 999 permutations, including tests that jointly reassigned the predictors within each environmental domain among villages.

### Environmental associations and residual covariation among Anopheles taxa

For multivariate taxon-level modelling, we retained 11 taxa recorded at ≥ 10 sampling points across ≥ 4 villages. We fitted Hierarchical Modelling of Species Communities (HMSC) to characterise taxon-specific environmental associations, residual associations among taxa and variation attributable to environmental predictors and random effects (Ovaskainen et al. 2017). A two-part modelling approach was used, comprising a probit model for occurrence and a Gaussian model of log-transformed positive catches for abundance conditional on occurrence. Fixed effects included 13 standardised sampling-point environmental predictors and sampling-context covariates (collection method, collection season and livestock presence). Random effects comprised a spatially structured village effect, based on village centroids, and an unstructured sampling-point effect, each with latent factors estimating residual associations among taxa. Posterior distributions were estimated using four Markov chain Monte Carlo chains, each retaining 250 samples after 62,500 transient iterations with a thinning interval of 500. Convergence was assessed using potential scale reduction factors and effective sample sizes and was satisfactory (potential scale reduction factors ≤ 1.15; effective sample sizes ≥ 96 of 1,000 posterior samples). Environmental associations were evaluated using 95% credible intervals, while residual taxon associations were summarised using posterior directional support ≥0.95. Taxon-level variance partitioning quantified the relative contributions of environmental predictors, sampling context and random effects to explained variation. Predictive performance for occurrence in unsampled villages was assessed using five-fold cross-validation withholding entire villages and compared between full models and environment-only models without random effects.

## Results

### Sampling sites spanned six environmental strata

The sampling sites encompassed strong environmental heterogeneity. The broken-stick criterion retained three principal components, explaining 66.9% of environmental variation, while PC1–PC2 (52.0%) supported the largest reproducible k-means partition, comprising six environmental strata (prediction strength = 0.844; bootstrap Jaccard = 0.951–0.995; Fig. 2a–b). These strata spanned semi-arid and seasonal inland environments through humid highland, coastal and lakeshore settings, with additional differentiation in elevation, cropland, vegetation cover and temperature seasonality (Table S2).

**Fig. 2.**
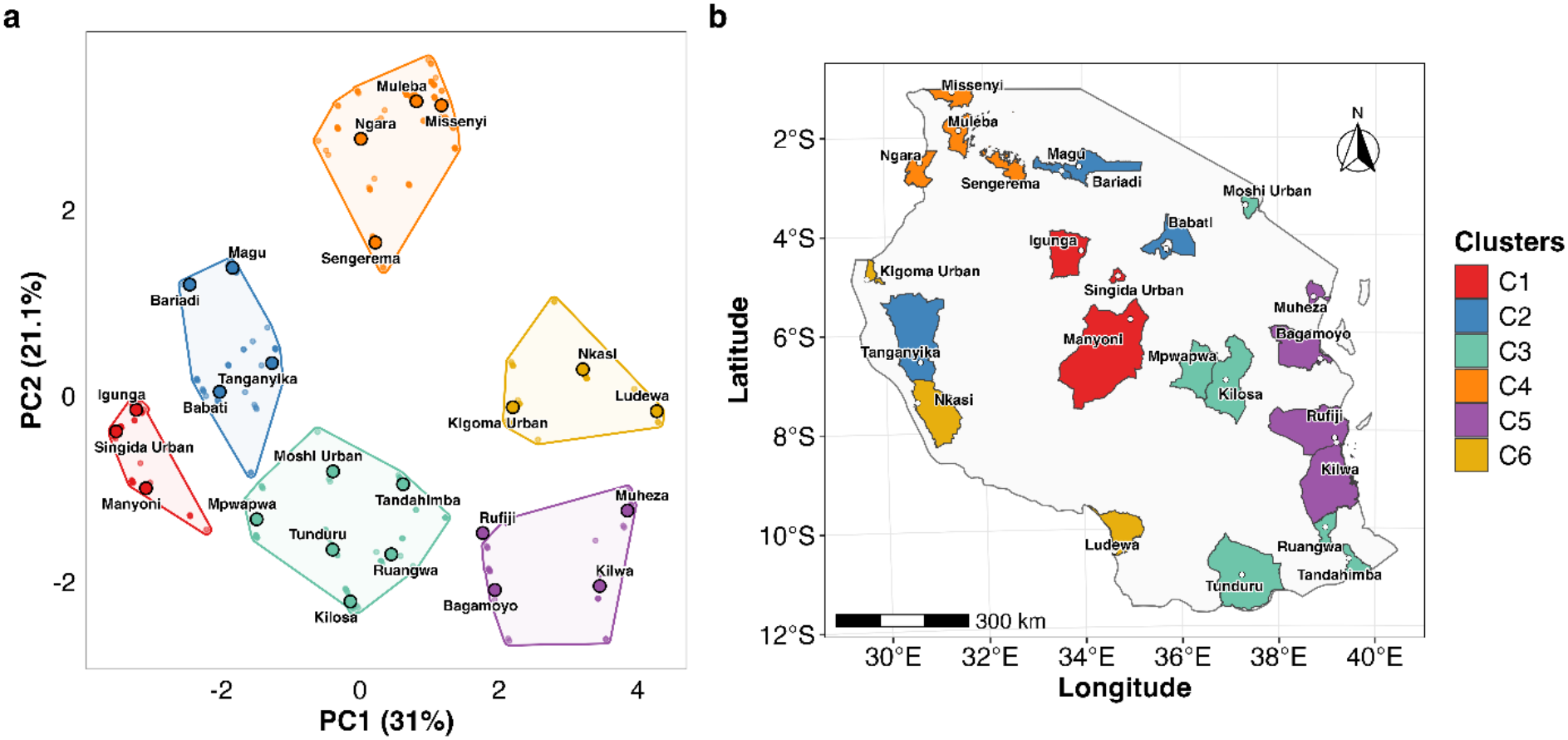
Environmental heterogeneity and descriptive environmental strata across sampled sites. (a) Principal component analysis of 15 standardised environmental predictors. The first two axes explain 52.0% of total variation. Small points represent sampling points, large, labelled points represent district mean scores, and hulls outline six descriptive k-means strata (C1–C6). (b) Sampled districts coloured by the modal stratum among their sampling points; white markers indicate ward centroids. District colours describe the sampled locations (just one village in the district) and do not imply environmental uniformity throughout each district. Stratum characteristics and stability assessments are provided in Table S2.

### Taxon composition, alpha diversity and dominance

A total of 7,580 *Anopheles* mosquitoes representing 17 taxa were recorded across the 442 analysed sampling points (Fig. 3). *An. arabiensis* was the most abundant taxon (n = 3,038; 40.1% of the catch; 62.7% of points), followed by *An. pharoensis* (n = 1,573; 20.8% of the catch; 13.1% of points). The next most abundant taxa were *An. funestus* (n = 838; 11.1% of the catch; 38.5% of points), *An. squamosus* (n = 671; 8.9% of the catch; 4.1% of points), *An. coustani* s.l. (n = 669; 8.8% of the catch; 5.9% of points), *An. gambiae* s.s. (n = 243; 3.2% of the catch; 24.0% of points) and *An. rivulorum* (n = 188; 2.5% of the catch; 6.1% of points). The remaining ten taxa (*An. ziemanni*, *An. quadriannulatus*, *An. leesoni*, *An. marshallii* s.l., *An. pretoriensis*, *An. longipalpis* type C, *An. funestus*-like, *An. parensis*, *An. rufipes* and *An. maculipalpis*) each contributed less than 2% of the catch and occurred at fewer than 4% of points. At the district level, *An. arabiensis* was the dominant taxon in 13 of 24 districts, *An. funestus* in five, *An. pharoensis* and *An. gambiae* s.s. in two each, and *An. squamosus* and *An. coustani* s.l. in one each (Fig. 3).

**Fig. 3.**
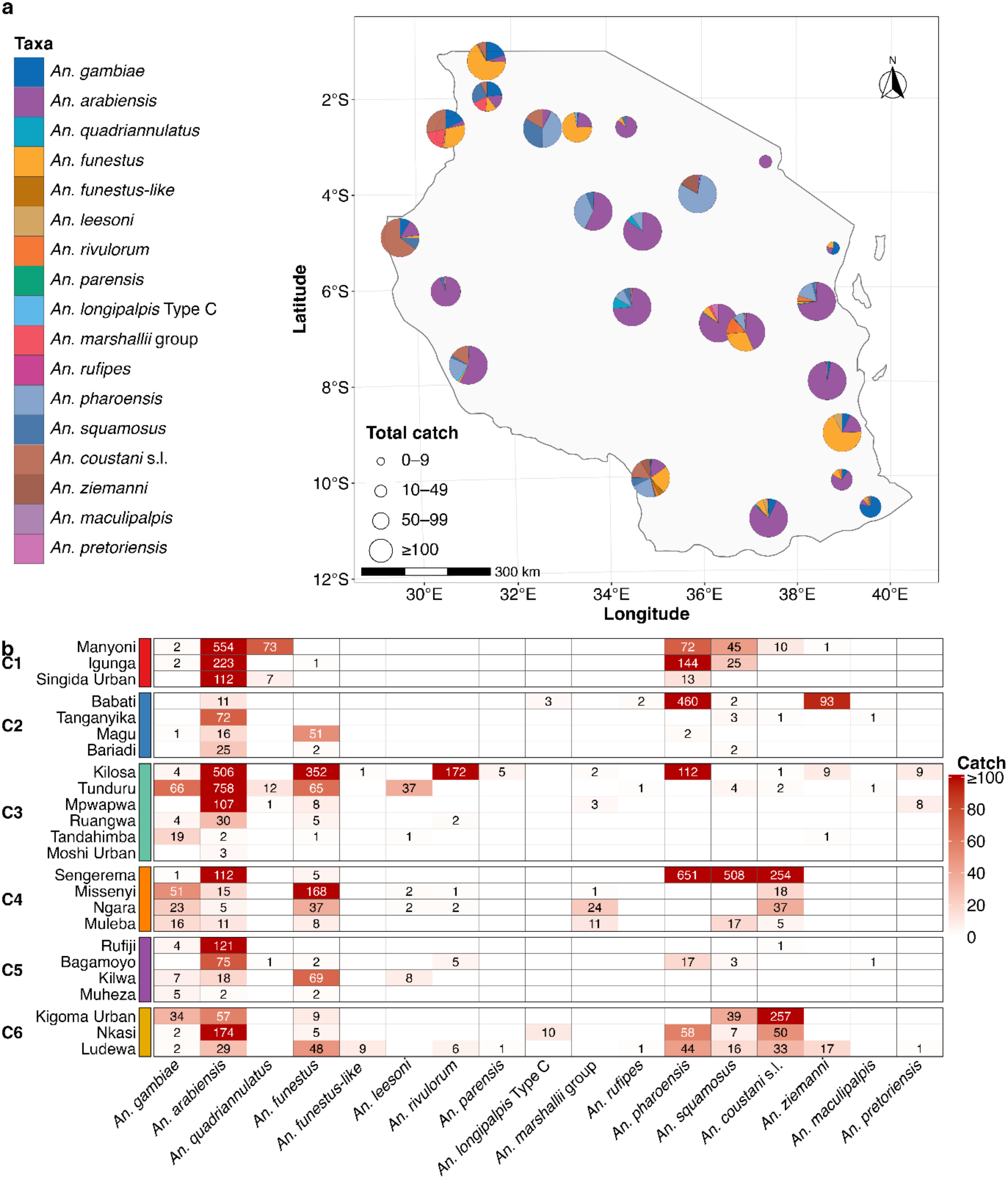
Spatial variation in *Anopheles* assemblage composition and abundance. (a) Relative taxonomic composition by district, with pie size indicating total catch (0–9, 10–49, 50–99 and ≥100 individuals). (b) Taxon-specific catches across districts, grouped by modal environmental stratum among sampled points (C1–C6) and ordered by total catch within each stratum. Columns represent 17 taxa arranged taxonomically. Cell values indicate observed catches, with blank cells representing zero catches. Colour intensity is capped at 100 individuals.

District-level taxon richness (S) ranged from 1 to 12 (median = 5; mean = 5.58) and Shannon diversity (H′) from 0 to 2.00 (median = 0.92; mean = 0.91). Among districts with more than one taxon, Pielou evenness (J′) ranged from 0.17 to 0.96 (median = 0.53; mean = 0.56) (Table S3). Richness was highest in Ludewa (S = 12) and Kilosa (S = 11). Evenness was high in Muleba (J′ = 0.96) and Ngara (J′ = 0.82); Muheza also had high evenness (J′ = 0.91), but from only nine mosquitoes. Berger–Parker dominance (d) ranged from 0.23 in Ludewa to 1.00 in Moshi Urban, where a single taxon was recorded among three mosquitoes, and was also high in Rufiji (d = 0.96) and Tanganyika (d = 0.94). High richness did not imply evenness: in high-catch districts such as Tunduru (S = 9; J′ = 0.36) and Manyoni (S = 7; J′ = 0.48), relatively rich assemblages were dominated by a single taxon.

### Environmental drivers of assemblage composition

*Anopheles* assemblage composition varied primarily along climatic gradients. This association was supported by both PERMANOVA (p = 0.017) and village-level RDA, with climate accounting for 30% of variation in village-pooled assemblage composition (adjusted R² = 0.30, p < 0.001). Neither land cover nor livestock density showed detectable associations at this broad spatial scale (PERMANOVA p = 0.27 and p = 0.32, respectively). At the local scale, compositional differences within villages were associated only with livestock density, which accounted for 0.3% of variation (adjusted R² = 0.003, p = 0.044); neither land cover nor climate was significant. Ordination showed that these climatic gradients were accompanied by differences in the relative dominance of major vector taxa (Fig. 4a). In the community PCA, the first two principal components accounted for 47.1% and 21.1% of compositional variation, respectively. *An. arabiensis*-dominated assemblages tended to occur towards the drier, more precipitation-seasonal end of the ordination, which also aligned with greater cropland and bare-ground cover, whereas assemblages dominated by *An. gambiae* s.s. and *An. funestus* s.s. aligned with more humid, higher-rainfall environments. The second axis captured further differentiation in assemblage composition, with *An. gambiae* s.s.-dominated assemblages aligned with built-up cover and *An. funestus* s.s.-dominated assemblages with tree and shrub cover.

**Fig. 4.**
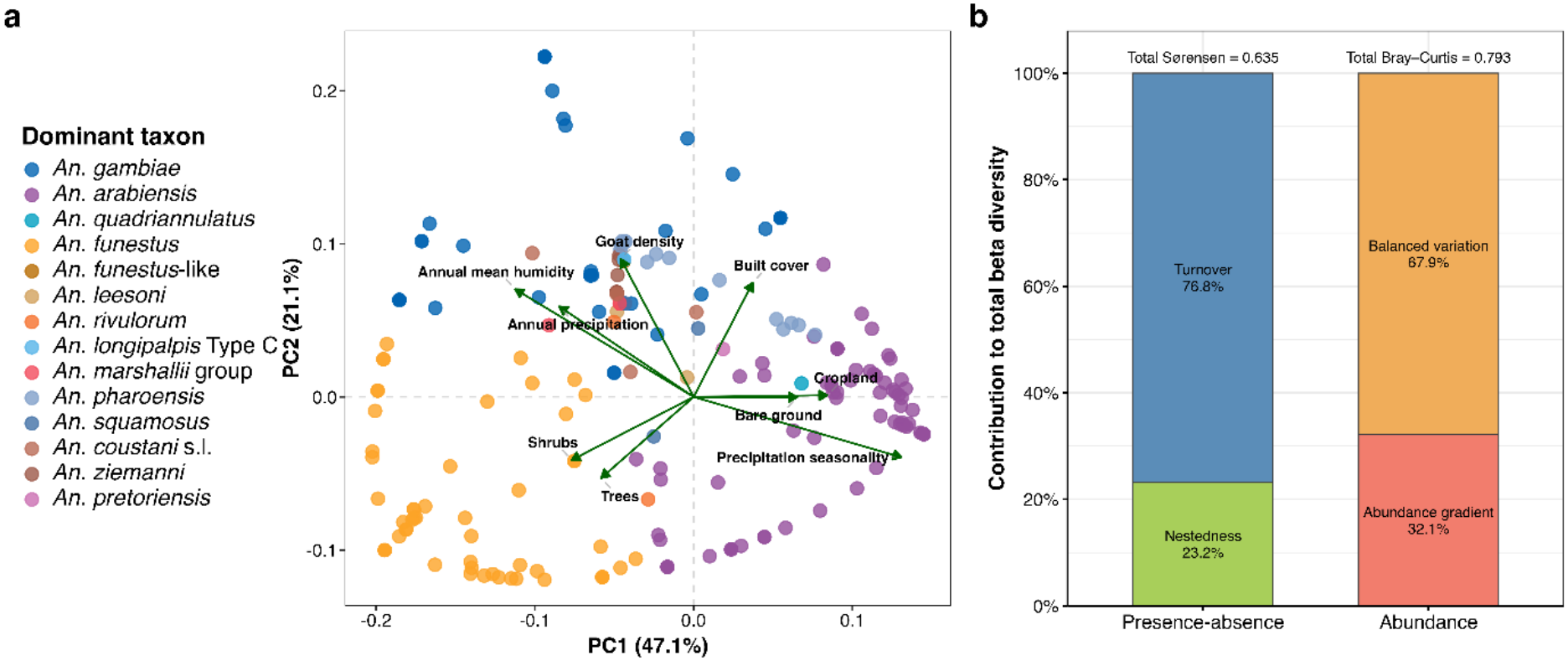
***Anopheles* assemblage structure and beta-diversity decomposition.** (a) PCA of Hellinger-transformed taxon abundances, with the first two axes explaining 47.1% and 21.1% of compositional variance. Points represent sampling points coloured by their dominant taxon. Arrows show descriptive environmental fits with R² ≥0.05. (b) Decomposition of mean pairwise Sørensen dissimilarity (0.635) into turnover (76.8%) and nestedness-resultant dissimilarity (23.2%) and mean pairwise Bray–Curtis dissimilarity (0.793) into balanced abundance variation (67.9%) and abundance gradients (32.1%).

### Turnover and balanced abundance variation dominated beta diversity

Presence–absence differences among sites primarily reflected contrasting taxon combinations. Mean pairwise Sørensen dissimilarity was 0.64, of which turnover accounted for 77% and nestedness-resultant dissimilarity for 23**%,** indicating that assemblages mainly contained different combinations of taxa rather than forming nested subsets. Mean pairwise Bray–Curtis dissimilarity was 0.79, of which balanced abundance variation accounted for 68% and abundance gradients for 32%, indicating predominantly reciprocal differences in taxon abundances among sites (Fig. 4b).

### Spatial structure in assemblage composition largely reflected climate

*Anopheles* assemblages were most similar within villages and tended to become less similar with increasing geographic separation (Fig. 5a). Mean Bray–Curtis similarity, ranging from 0 for completely dissimilar assemblages to 1 for identical composition, was 0.47 within villages, compared with 0.33 between villages separated by 10–150 km and 0.23–0.28 beyond 300 km (Fig. 5a). Broad-scale spatial structure accounted for 16% of variation in village-pooled assemblage composition (adjusted R² = 0.16, p = 0.005), but this spatial signal largely overlapped with climatic variation. After accounting for space, the estimated unique climatic fraction was 13% (adjusted R² = 0.13, p = 0.057), whereas no additional spatial association was detected after accounting for climate (p = 0.49). Neither land cover nor livestock density showed detectable associations with village-pooled composition in separate RDAs (p = 0.84 and p = 0.15, respectively). No additional within-village spatial structure was detected after accounting for environment and sampling context (p = 0.232). A generalised dissimilarity model (GDM) explained 29.4% of deviance in compositional dissimilarity between villages (p = 0.037), with no fitted contribution from geographic distance or tree, shrub, bare-ground or cropland cover. Variation partitioning attributed 15.9% of total compositional variation uniquely to measured environment, 2.5% to broad-scale spatial structure and 4.4% to sampling context (collection season, sampling round, collection method and livestock presence). Shared fractions accounted for a further 10.5%, including 8.0% shared between environment and space alone. Together, these components accounted for 33.3% of compositional variation (Fig. 5b).

**Fig. 5.**
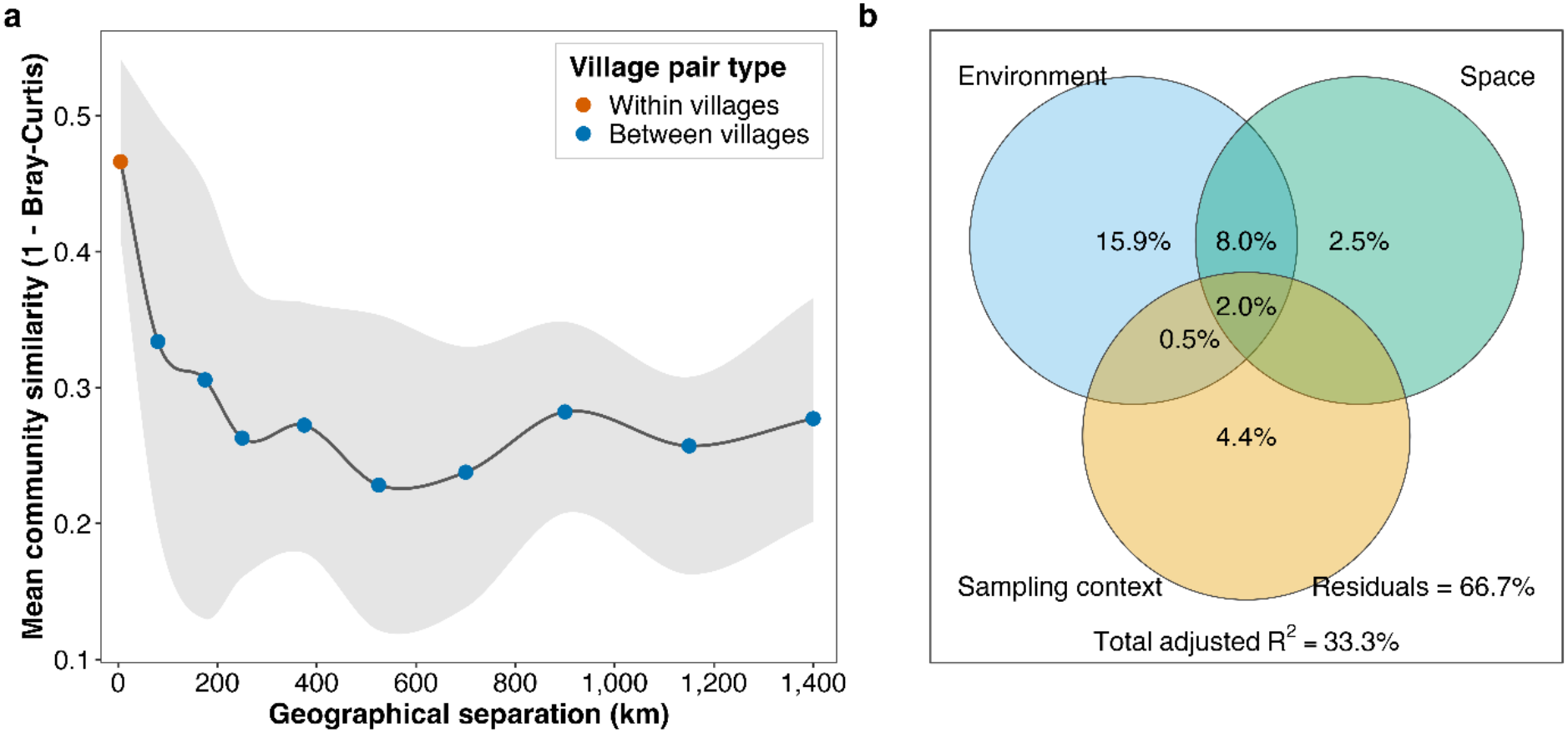
Spatial similarity and variation partitioning of *Anopheles* assemblage composition. (a) Mean Bray–Curtis similarity (1 − dissimilarity) for sampling-point pairs within villages and between villages across geographic distance classes. Points show class means; the grey band represents 95% intervals obtained by resampling whole villages. Connecting curves are interpolated between class summaries. (b) Three-set variation partitioning of Hellinger-transformed assemblage abundances among measured environment (six climatic predictors, five land-cover predictors, and cattle and goat densities), spatial structure, and sampling context (collection season, sampling round, collection method and livestock presence). Values represent unique and shared adjusted R² fractions of total compositional variation. The complete model explains 33.3%; 66.7% remains unexplained.

### Climate accounted for most explained occurrence variation

Climate accounted for the largest share of explained occurrence variation in six of the 11 modelled taxa, including *An. pharoensis* (47%), *An. arabiensis* (44%) and *An. gambiae* s.s. (38%), whereas land cover did so for *An. coustani* s.l., *An. rivulorum*, *An. leesoni* and *An. marshallii* s.l. For *An. funestus* s.s., village-level effects accounted for 57% of explained occurrence variation (Fig. 6c). *Anopheles arabiensis* occurrence was associated with higher annual mean temperature, and *An. gambiae* s.s. occurrence with higher humidity and goat density, whereas *An. funestus* s.s. showed no supported occurrence associations. *Anopheles pharoensis* occurrence was associated with lower humidity, a narrower diurnal temperature range, greater temperature seasonality and less built-up cover. Among the remaining taxa, *An. squamosus* occurrence was associated with lower humidity and a narrower diurnal temperature range, *An. ziemanni* with greater temperature seasonality, *An. quadriannulatus* with greater precipitation seasonality, *An. rivulorum* with greater shrub cover and lower precipitation seasonality, and *An. marshallii* s.l. with greater shrub cover and goat density; *An. coustani* s.l. and *An. leesoni* showed no supported associations (Fig. 6a). Where present, *An. arabiensis* abundance was positively associated with precipitation seasonality and cattle density and negatively associated with tree and bare-ground cover, whereas *An. funestus* s.s. abundance was negatively associated with goat density (Fig. 6b). Supported residual associations occurred only at the village level: *An. pharoensis* was negatively associated with *An. funestus* s.s. and *An. gambiae* s.s., whereas *An. funestus* s.s. was positively associated with *An. gambiae* s.s. and *An. rivulorum* (Fig. 6d). In-sample discrimination was high (mean in-sample AUC 0.95; Tjur R² 0.09–0.52), but predictive discrimination in village-blocked cross-validation was modest (mean AUC 0.61 for the full model and 0.65 for the environment-only model). Discrimination was highest for *An. squamosus*, *An. quadriannulatus* and *An. arabiensis* and weakest for *An. funestus* s.s. and *An. rivulorum* (Table S4).

**Fig. 6.**
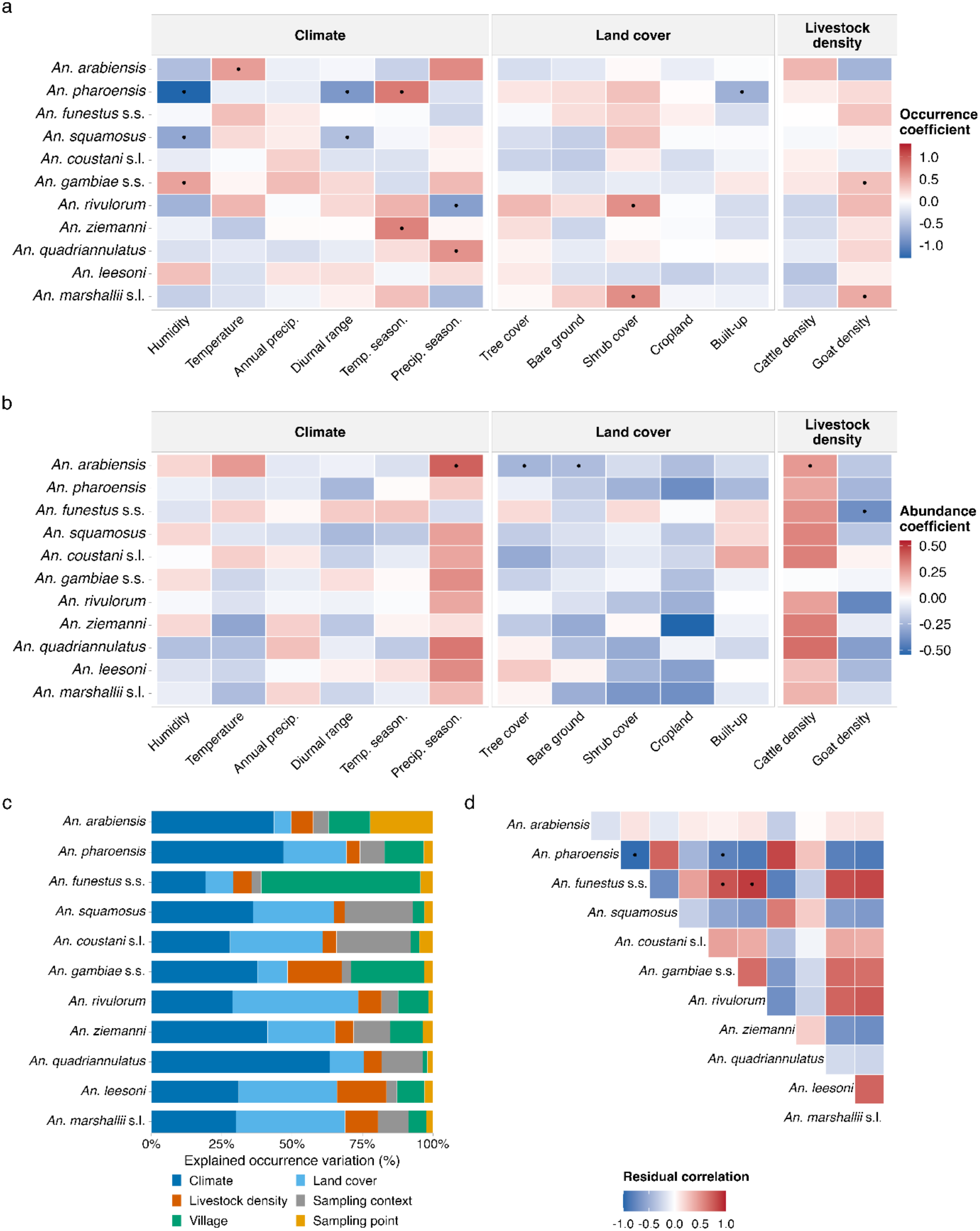
Taxon-specific environmental associations and residual correlations from Bayesian hurdle joint species models fitted using Hierarchical Modelling of Species Communities. (a) Posterior mean occurrence coefficients on the probit scale and (b) conditional positive-catch abundance coefficients on the log-count scale for standardised environmental predictors. Blue and red indicate negative and positive coefficients; black dots indicate central 95% posterior credible intervals excluding zero. (c) Contributions of climate, land cover, livestock density, sampling context and village- and sampling-point random effects to model-explained occurrence variation; each bar sums to 100%. (d) Village-level residual correlations among taxa, with black dots indicating posterior probability of the correlation’s sign ≥0.95.

## Discussion

Understanding how malaria vector assemblages vary across heterogeneous landscapes is important for interpreting geographic differences in vector ecology and informing locally appropriate surveillance. In this nationwide survey, we show that *Anopheles* assemblages across Tanzania are differentiated primarily along broad climatic gradients, with contrasting landscapes supporting distinct combinations of taxa and shifts in their relative dominance rather than simply richer or poorer subsets of the same fauna. Although previous studies have linked mosquito community composition to local habitat and land use (Trivellone et al. 2022; Almeida et al. 2023), our findings demonstrate that this differentiation extends across broad geographic scales, with measured environmental variation explaining a larger share of compositional differences than spatial structure alone. Importantly, individual taxa show distinct environmental responses, indicating that the conditions associated with their dominance within an assemblage do not necessarily correspond to those associated with greater abundance across landscapes. Such organisation is consistent with a metacommunity perspective in which environmental sorting contributes to regional differences in community composition (Cottenie 2005), alongside spatial structure and local ecological heterogeneity (Heino et al. 2015). The resulting variation in which taxa coexist and dominate locally reveals ecological differences among malaria transmission landscapes that individual species distributions alone cannot capture.

Across the sampled landscapes, *Anopheles* assemblages differed along broad gradients of humidity, temperature and precipitation seasonality. This differentiation is biologically consistent with the influence of temperature and moisture on aquatic development and adult survival (Lyons et al. 2012, 2013; Mordecai et al. 2013), as well as the availability and persistence of breeding habitats (Minakawa et al. 2002; Yamana and Eltahir 2013). Seasonal rainfall may favour taxa capable of exploiting temporary aquatic habitats (Sinka et al. 2010; Mala et al. 2011), whereas wetter environments may support species associated with more persistent water bodies (Jiang et al. 2021; Kahamba et al. 2024a, b, 2026; Msugupakulya et al. 2024). Because the *Anopheles* life cycle connects aquatic development with terrestrial resting, feeding and dispersal environments (Kitron 1998), these gradients may influence assemblage composition through effects on both aquatic and terrestrial stages. The same environmental contrasts may also contribute to the observed geographic distance decay, as geographically separated assemblages often experience different climatic conditions (Soininen et al. 2007;

Graco-Roza et al. 2022). Indeed, measured environmental variation accounted for considerably more unique compositional variation than spatial structure alone, although part of their influence was shared. At local scales, dispersal among nearby breeding, resting and feeding habitats may further contribute to greater assemblage similarity within villages (Costantini et al. 1996; Takken et al. 1998; Epopa et al. 2017; Ntabaliba et al. 2023). These patterns are consistent with environmental sorting across spatially structured landscapes, although the analyses do not establish the underlying filtering or dispersal mechanisms.

The predominance of turnover and balanced abundance variation indicates that assemblages differed mainly in the combinations of taxa present and showed reciprocal abundance contrasts, with some taxa more abundant and others less abundant across sites. Similar patterns of turnover have been reported in mosquito communities across contrasting forest and human-modified habitats in the Brazilian Amazon (Almeida et al. 2023), consistent with contrasting environments supporting taxa with different ecological requirements (Leibold et al. 2004; Sinka et al. 2010). A humid landscape supporting greater representation of *An. gambiae* s.s. or *An. funestus* s.s. is therefore not simply a richer equivalent of a more seasonal landscape dominated by *An. arabiensis*. These communities differ in the identity and dominance of mosquitoes with contrasting habitat requirements, host preferences and biting behaviours (Sinka et al. 2010; Stevenson and Norris 2016). Such differentiation demonstrates why species richness alone cannot adequately describe ecological variation among malaria vector assemblages.

The widespread dominance of *An. arabiensis*, which accounted for 40.1% of identified catches and dominated assemblages in 13 of the 24 sampled districts, provides a biologically meaningful example of this differentiation. Its occurrence association with warmer conditions is consistent with the greater heat tolerance reported for adult *An. arabiensis* relative to *An. gambiae* s.s. (Kirby and Lindsay 2004). Its greater representation in precipitation-seasonal landscapes is consistent with previous reports of its predominance in relatively dry environments (Lindsay et al. 1998; Sinka et al. 2010) and ability to exploit temporary aquatic habitats (Sinka et al. 2010), which may favour persistence where breeding opportunities fluctuate. Its environmental associations nevertheless differed between relative dominance and abundance where present. Although dominance aligned with bare-ground cover in the community ordination, abundance where captured declined with both tree and bare-ground cover but increased with precipitation seasonality and cattle density after adjustment for other predictors. The cattle-density association is biologically consistent with documented cattle feeding and flexible host selection in Tanzania (Mahande et al. 2007; Mayagaya et al. 2015; Mlacha et al. 2020). Together, these associations suggest that host availability may complement seasonal breeding opportunities in supporting higher local abundance. Extensive tree cover may reduce the availability of sunlit aquatic habitats commonly exploited by *An. arabiensis* (Gillies and Coetzee 1987; Msugupakulya et al. 2024), whereas extensive bare ground may indicate insufficient breeding habitat to sustain high densities even where the species can persist (Himeidan and El Rayah 2008; Eba et al. 2021). Greater precipitation seasonality may provide periodic breeding opportunities where seasonal rainfall replenishes suitable aquatic habitats (Msugupakulya et al. 2024). Thus, the ability of *An. arabiensis* to persist under relatively dry conditions may favour its dominance where other taxa become less abundant (Lindsay et al. 1998; Sinka et al. 2010), whereas higher local abundance may depend on habitat openness, seasonal water availability and alternative host availability.

The contrasting patterns of *An. gambiae* s.s. and *An. funestus* s.s. suggest that broad climatic conditions alone do not fully explain local vector dominance. In the community ordination, assemblages dominated by either species aligned with relatively humid environments, but *An. gambiae* s.s.-dominated assemblages aligned more closely with built-up cover, whereas *An. funestus* s.s.-dominated assemblages aligned with tree and shrub cover. These differences are consistent with their established aquatic habitat ecology: *An. gambiae* s.s. commonly exploits small, sunlit habitats (Munga et al. 2006; Mala et al. 2011), including those modified by human activities (Awolola et al. 2007; Kamdem et al. 2012), whereas *An. funestus* s.s. is more closely associated with persistent, vegetated water bodies (Nambunga et al. 2020; Kahamba et al. 2022). The positive occurrence association between *An. gambiae* s.s. and humidity is also consistent with its greater representation in wetter environments, contrasting with the tolerance of *An. arabiensis* to drier conditions (Lindsay et al. 1998; Minakawa et al. 2002). For *An. funestus* s.s., village-level effects accounted for 57% of explained occurrence variation, indicating substantial residual variation among villages after accounting for the measured predictors. Previous studies indicate that the availability of persistent aquatic habitats (Msugupakulya et al. 2024), vegetation around breeding sites (Nambunga et al. 2020) and local hydrological conditions (Jiang et al. 2021) may contribute to such variation among villages. Thus, while climatic conditions provide a broad environmental context for both vectors, finer-scale habitat heterogeneity may help explain their contrasting distributions and dominance within otherwise similar landscapes.

Further ecological differentiation was evident in *An. pharoensis*, which contributed 20.8% of the total catch but occurred at only 13.1% of sampling points, indicating a relatively concentrated distribution. Its occurrence was negatively associated with humidity and mean diurnal temperature range but positively associated with temperature seasonality. Although drier environments often experience greater daily temperature fluctuations, these opposing associations are not necessarily contradictory. Mean diurnal range describes average day–night temperature differences, whereas temperature seasonality measures variation in monthly mean temperatures across the year (Karger et al. 2017). These associations suggest that *An. pharoensis* may occur in relatively low-humidity landscapes with pronounced seasonal temperature variation but smaller daily thermal fluctuations. This is biologically plausible because daily temperature variation can alter development, survival and thermal performance in ectothermic insects, with potentially adverse effects under warmer conditions (Paaijmans et al. 2013). The negative diurnal-range association may therefore reflect an additional thermal constraint, although this physiological mechanism was not directly tested. Importantly, occurrence in relatively dry landscapes does not imply an absence of suitable breeding habitats. Studies in semi-arid Kenya have documented *An. pharoensis* in permanent and semi-permanent aquatic habitats (Arum et al. 2010), while investigations in Ethiopia have associated the species with natural swamps, vegetation and algae-rich water bodies (Kenea et al. 2011). These findings suggest that *An. pharoensis* may persist and become locally abundant in seasonally variable landscapes where suitable aquatic habitats remain available, while excessive daily thermal variation could impose an additional ecological constraint.

Several secondary taxa, including *An. squamosus*, *An. coustani* s.l. and *An. ziemanni*, are known to exploit cattle and other non-human hosts (Fornadel et al. 2011; Karisa et al. 2022; Katusi et al. 2022), yet similarities in host use do not necessarily imply similar habitat requirements. The association of *An. squamosus* with lower humidity and *An. ziemanni* with greater temperature seasonality resembles the climatic responses of *An. pharoensis*, whereas the association of *An. quadriannulatus* with greater precipitation seasonality is consistent with the abundance response of *An. arabiensis*. These similarities suggest that different taxa may benefit from particular climatic conditions while differing in their capacity to exploit available aquatic habitats. Indeed, observations from the Kilombero Valley showed that *An. squamosus* declined as larger aquatic habitats dried, whereas *An. coustani* persisted in smaller water bodies extending into the dry season (Katusi et al. 2022). Similarly, the association of *An. Rivulorum* with greater shrub cover parallels the ordination pattern for *An. funestus* s.s.-dominated assemblages, consistent with their established use of vegetated aquatic habitats (Gillies and Smith 1960; Govella et al. 2013). For *An. marshallii* s.l., the associations with shrub cover and goat density may reflect the combined importance of suitable habitats and host availability. However, evidence of predominantly bovine feeding in Ethiopian populations (Massebo et al. 2015), and substantial human feeding in Nigeria (Oduola et al. 2025), suggests that host use may vary across ecological settings. Together, these patterns suggest that climatic suitability, aquatic habitat persistence, vegetation structure and host availability may contribute differently to the distributions of taxa sharing some aspects of their ecological requirements.

Such overlap in habitat requirements may also create opportunities for interspecific competition, particularly where species share limited aquatic breeding resources. In the South Pare region of Tanzania, the near-elimination of *An. funestus* s.s. following indoor residual spraying was accompanied by an approximately sevenfold increase in *An. rivulorum* abundance, consistent with competitive release within overlapping ecological niches (Gillies and Smith 1960; Smith 1962; Lounibos 2007). More recently, *An. rivulorum* and *An. parensis* became more prominent following the decline of *An. funestus* s.s. under sustained indoor residual spraying in south-eastern Zambia (Chinula et al. 2026). Similar opportunities for competition may exist between *An. gambiae* s.s. and *An. arabiensis*, despite their contrasting patterns of regional dominance described above. Both species can exploit the same small, temporary aquatic habitats (Gimnig et al. 2001), where experimental studies have demonstrated interspecific larval competition (Schneider et al. 2000; Koenraadt and Takken 2003; Koenraadt et al. 2004; Kirby and Lindsay 2009; Paaijmans et al. 2009). Field observations from East Africa have also documented a shift towards *An. arabiensis* predominance accompanying declines in *An. gambiae* s.s. following insecticide-treated net interventions, consistent with potential competitive release (Russell et al. 2011; Qureshi and Connolly 2021). However, differential susceptibility to indoor interventions provides another important explanation for changes in species dominance, as illustrated by historical observations from South Africa, where indoor spraying largely eliminated *An. funestus* s.s. while *An. arabiensis* persisted as a principal vector (Mabaso et al. 2004; Coetzee et al. 2013). These studies illustrate how competition and differential responses to control may modify relative abundance within environmentally suitable landscapes, although their contributions to the assemblage patterns observed here remain unresolved.

The distinction between broad environmental gradients and local habitat requirements may help explain the differing assemblage-level and taxon-specific findings. Land cover contributed the largest share of explained occurrence variation in several taxa despite no detectable association with assemblage composition, whereas livestock density was associated with composition within villages as well as with individual taxon responses. The approximately 1-km land-cover predictors described broad habitat composition rather than the distribution and connectivity of individual habitat patches, while mosquito breeding, resting and host-seeking conditions can vary considerably over much finer distances (Kitron 1998; Ndenga et al. 2011). Agricultural fields, vegetation edges, drainage features and small aquatic habitats may therefore provide contrasting ecological conditions within landscapes classified under similar land-cover proportions (Dongus et al. 2009; Jiang et al. 2021). Similarly, raster-derived livestock density describes the wider distribution of potential hosts rather than their immediate availability to host-seeking mosquitoes, which also depends on local host distribution and species-specific feeding behaviour (Mahande et al. 2007; Mwalugelo et al. 2024). Livestock kept near households may consequently influence mosquito activity even where broader livestock densities are relatively low. The positive association between *An. gambiae* s.s. occurrence and goat density could therefore reflect local host availability or correlated characteristics of human-modified environments rather than a direct preference for feeding on goats. These differences between landscape-level predictors and local ecological resources may contribute to variation in environmental associations among taxa and across spatial scales.

Ecological variation not captured by these broad environmental predictors may also contribute to the residual associations observed among taxa. At the village level, *An. pharoensis* was negatively associated with *An. gambiae* s.s. and *An. funestus* s.s., whereas *An. funestus* s.s. was positively associated with both *An. gambiae* s.s. and *An. rivulorum*. Because these relationships persisted after accounting for the measured environmental predictors, they may reflect additional differences in aquatic habitat availability, hydrological conditions, vegetation structure or other local ecological characteristics (Sinka et al. 2010; Jiang et al. 2021). Although residual associations do not establish direct competitive or facilitative interactions, they identify co-occurrence patterns among villages that remain unexplained by the measured environmental predictors.

These ecological differences have implications for malaria vector surveillance and control. In humid environments where *An. gambiae* s.s. and *An. funestus* s.s. are more prominent, their tendencies towards anthropophilic feeding and indoor resting (Sinka et al. 2010; Kaindoa et al. 2017) make insecticide-treated nets and indoor residual spraying particularly relevant, although their effectiveness depends on local insecticide resistance (Matowo et al. 2021, 2023) and resting behaviour (Msugupakulya et al. 2020). In precipitation-seasonal environments, where *An. arabiensis* tended to dominate assemblages, its flexible host choice and outdoor biting may favour persistence under indoor-focused interventions and contribute to residual transmission (Mahande et al. 2007; Killeen 2014; Mayagaya et al. 2015). Its greater abundance at higher cattle densities raises a further consideration because livestock may reduce exposure through “zooprophylaxis” by diverting bites from humans (Killeen et al. 2001; Saul 2003; Mayagaya et al. 2015), or increase transmission through “zoopotentiation” by improving mosquito survival and supporting larger vector populations (Saul 2003). Surveillance in cattle-rich settings should therefore identify the vector species present, their blood-meal hosts and where they bite people, to guide the choice of complementary interventions. Options include livestock-administered endectocides to suppress animal-feeding mosquitoes (Lyimo et al. 2017; Khaligh et al. 2021; Damene and Massebo 2024) and spatial repellents to reduce outdoor human–vector contact (Mmbando et al. 2023). These approaches may also be relevant to secondary vectors that exploit animal hosts and bite humans outdoors (Fornadel et al. 2011).

Several limitations should be considered when interpreting these findings. Although sampling covered environmentally diverse Tanzanian districts, logistical constraints and differences in collection conditions may have introduced spatial and seasonal sampling biases. Community analyses were restricted to 442 catch-positive sampling points across 24 villages, while species-level models included 11 of the 17 recorded taxa, limiting representation of rarer species and excluding locations without identified catches. Observed occurrence also reflects mosquito detection rather than detection-adjusted occupancy (MacKenzie et al. 2002). Furthermore, climatic predictors represented long-term conditions at approximately 1-km resolution rather than the microclimatic conditions experienced by mosquitoes at individual households, resting sites and aquatic habitats. Fine-scale thermal and moisture variation can influence mosquito development (Paaijmans et al. 2010), abundance and biting behaviour (Ngowo et al. 2017), potentially contributing to local differences not captured by our analyses.

Taken together, our findings indicate that *Anopheles* assemblages vary across heterogeneous landscapes mainly in which taxa occur and which dominate. Broad climatic gradients provide the context for this variation, within which individual taxa show distinct environmental associations. Taxa that share similar climatic conditions can still differ in their land-cover associations, while abundance can vary with factors such as alternative host availability. Community-level and taxon-specific analyses are therefore complementary, because the environmental associations of an assemblage do not fully describe those of its constituent taxa. For surveillance, this supports stratifying site selection by climate so that sites represent contrasting climatic settings. Within each setting, site selection should also represent variation in land cover and the types and availability of alternative hosts. Monitoring vector composition and abundance at these sites would allow surveillance to capture broad climatic differences among assemblages alongside local variation, providing an ecological basis for setting control priorities.

## Statements and Declarations

## Acknowledgements

We thank the local leaders and communities in the 25 study districts for their collaboration and support, and we are grateful to the volunteers who took part in the study. We thank Amos Thomas for assistance with field mosquito collection, Eldad Govella for logistical support and driving during fieldwork, and Dickson Msaky for technical support with electronic data capture, including maintenance of the MosquitoDB system used during field data collection.

## Author contributions

NJG conceived the study, developed the study protocol and secured funding, with conceptual and protocol-development support from HMF. MEB conducted field data collection with support from NJG. MEB curated and analysed the data under the supervision of PK, MMB, AM, HS, LN, MKNL and NJG. MEB, PK, MMB, AM, HS, GFK, LN, MKNL and NJG contributed to data interpretation. MEB, MKNL and NJG drafted the manuscript; GFK, LN and HMF critically reviewed it for important intellectual content; and MEB, MKNL and NJG finalised it. All authors read and approved the final version of the manuscript.

## Data availability

Aggregated data supporting the main findings of this article are provided within the manuscript and Online Resource 1. Restricted specimen-level data may be made available to qualified researchers upon reasonable request through the VBDs360 database (https://info.vbds360.io/projects), subject to review and approval through the relevant data-governance process. Access to and use of these data must protect participant confidentiality and household privacy and comply with the ethical approvals and data-use agreements under which the data were collected.

## Ethics approval

Ethical approval for this study was obtained from the National Institute for Medical Research (NIMR), Tanzania (NIMR/HQ/R.8a/Vol.IX/3390), and the Institutional Review Board of the Ifakara Health Institute (IHI-IRB No. 9-2020).

## Consent to participate

Before participation, all volunteers received a detailed verbal explanation of the study objectives and procedures, after which written informed consent was obtained. The consent form and accompanying participant information sheet outlined confidentiality, voluntary participation, the right to withdraw at any time without consequence, and the potential risks and expected benefits of participation.

## Consent to publish

The manuscript does not contain identifiable individual-level participant data, images or personal details. Permission to publish this study was granted by NIMR (Ref. No. BD.242/437/01D/193).

