## Supplementary_Tables_S1-S4 for "Climatic gradients and landscape heterogeneity shape variation in *Anopheles* mosquito assemblage structure across Tanzania"

[*]**Corresponding author**: Maneno E. Baravuga; mbaravuga@ihi.or.tz


#### Supplementary tables


**Table S1** Definitions, units and analytical use of the environmental, sampling-context and spatial variables

**Table S2** Characteristics and resampling stability of the six environmental strata

**Table S3** Observed taxon diversity and dominance in the 24 sampled districts

**Table S4** Village-blocked cross-validated predictive performance of the HMSC occurrence model for the 11 modelled taxa

### Table S1 Definitions, units and analytical use of the environmental, sampling-context and spatial variables

| Variable | Units | Definition and ecological rationale | Environmental PCA | Community PCA fit | Domain PERMANOVA | Village-level RDA | Variation partitioning | HMSC | GDM |
| --- | --- | --- | --- | --- | --- | --- | --- | --- | --- |
| ***Climate*** | | | | | | | | | |
| Annual mean humidity | % | Long-term atmospheric moisture; a proxy for adult desiccation exposure, resting conditions and activity environments. | Yes | Yes | Yes | Yes | Yes | Yes | Yes |
| Annual mean temperature | °C | Background thermal regime relevant to aquatic development, adult survival, activity and climatic suitability. | Yes | Yes | Yes | Yes | Yes | Yes | Yes |
| Annual precipitation | mm | Average annual rainfall; a broad proxy for the formation and persistence of aquatic habitats. | Yes | Yes | Yes | Yes | Yes | Yes | Yes |
| Mean diurnal temperature range | °C | Mean day–night temperature difference, describing daily thermal fluctuation and environmental buffering. | Yes | Yes | Yes | Yes | Yes | Yes | Yes |
| Temperature seasonality | Raster index | Variation in monthly mean temperatures across the year, distinguishing relatively stable from seasonal thermal regimes. | Yes | Yes | Yes | Yes | Yes | Yes | Yes |
| Precipitation seasonality | Coefficient of variation | Within-year variation in monthly rainfall, relevant to the timing and persistence of aquatic habitats; not interannual rainfall unpredictability. | Yes | Yes | Yes | Yes | Yes | Yes | Yes |
| ***Land cover*** | | | | | | | | | |
| Tree cover | Proportion | Canopy and woody vegetation cover, which may indicate shading, buffered microclimates and vegetated resting or aquatic habitats. | Yes | Yes | Yes | Yes | Yes | Yes | Yes |
| Grassland cover | Proportion | Open vegetated landscapes and grazing settings. | Yes | | | | | | |
| Shrub cover | Proportion | Intermediate woody cover and vegetation edges, potentially describing partial shading and heterogeneous resting or aquatic habitats. | Yes | Yes | Yes | Yes | Yes | Yes | Yes |
| Cropland cover | Proportion | Agricultural land use and associated drainage, disturbance and human–livestock interfaces that may alter habitats and resource availability. | Yes | Yes | Yes | Yes | Yes | Yes | Yes |
| Built-up cover | Proportion | Settlement and built-up land cover, potentially associated with altered drainage, water storage and other modified habitats. | Yes | Yes | Yes | Yes | Yes | Yes | Yes |
| Bare-ground cover | Proportion | Exposed, sparsely vegetated surfaces, potentially associated with thermal exposure, runoff and context-dependent aquatic habitat availability. | Yes | Yes | Yes | Yes | Yes | Yes | Yes |
| ***Livestock density*** | | | | | | | | | |
| Cattle density | Heads per $km^2$ | Cattle availability and agro-pastoral context; cattle may provide alternative hosts for zoophilic or opportunistic mosquitoes. | | Yes | Yes | Yes | Yes | Yes | Yes |
| Goat density | Heads per $km^2$ | Goat availability and associated husbandry or settlement environments; an ecological proxy and may provide alternative hosts for zoophilic or opportunistic mosquitoes. | | Yes | Yes | Yes | Yes | Yes | Yes |

| | | | | | | | | | |
|---|---|---|---|---|---|---|---|---|---|
| ***Environmental descriptors used for stratification only*** | | | | | | | | | |
| Elevation | m | Topographic descriptor of broad climatic and ecological zonation; collinear with annual mean temperature. | Yes | | | | | | |
| Mean moisture index | Raster index | Composite descriptor of moisture availability. | Yes | | | | | | |
| Aridity index | Raster index | Broad descriptor of water limitation. | Yes | | | | | | |
| ***Sampling context*** | | | | | | | | | |
| Collection season | Categorical | Wet or dry sampling period | | | | | Yes | Cov. | |
| Livestock presence | Categorical | Field-recorded livestock presence at the trap, describing immediate sampling context rather than raster-derived livestock density. | | | | | Yes | Cov. | |
| Collection method | Categorical | Observation-process covariate representing differences among collection methods (mosquito traps). | | | Cov. | Cov. | Yes | Cov. | |
| Sampling round | Categorical | Survey round | | | | | Yes | | |
| ***Spatial structure*** | | | | | | | | | |
| PCNM eigenfunctions | Spatial axes | Three broad-scale village eigenfunctions representing spatial structure; a separate conditional test assessed additional within-village spatial structure. | | | | Yes | Yes | | |
| Geographic distance | km | Distance between villages. | | | | | | | Yes |
| Village and sampling-point random effects | Hierarchical | Spatial village random effect and unstructured sampling-point random effect, representing dependence among observations and residual taxon associations. | | | | | | Yes | |

Note: *Yes*, included as a predictor or spatial term; *Cov.*, included as an adjustment covariate; *blank*, not used. Environmental PCA, principal component analysis used to define the environmental strata (Table S2); community PCA fit, descriptive fits to the PCA of Hellinger-transformed taxon abundances (arrows shown for $R^2 \geq 0.05$; not significance tests); domain PERMANOVA, permutational multivariate analysis of variance of Bray–Curtis dissimilarities by environmental domain, with village-controlled permutations; village-level RDA, redundancy analysis of village-pooled composition; variation partitioning, three-set partition among environment, space and sampling context; HMSC, Hierarchical Modelling of Species Communities (Table S4); GDM, generalised dissimilarity modelling; PCNM, principal coordinates of neighbour matrices. Continuous predictors were standardised for modelling; cattle and goat densities were $\log(x + 1)$-transformed before standardisation. Environmental variables were represented at approximately 1-km resolution; temperature seasonality and composite indices retain their source raster scales. Cattle and goat densities came from the Global Pasture Watch 2020 livestock-density surfaces at native 1-km resolution; their denominator is potential livestock land, not a household catchment or a count of animals beside each trap. Raster livestock density and field-recorded livestock presence therefore describe different spatial supports.

### Table S2 Characteristics and resampling stability of the six environmental strata

| Characteristic | C1 | C2 | C3 | C4 | C5 | C6 |
| --- | --- | --- | --- | --- | --- | --- |
| ***Stratum and sampling coverage*** | | | | | | |
| Environmental description | Semi-arid central plateau | Cultivated highland plateau | Seasonal woodland–shrubland lowland | Humid aseasonal highland grassland (Great lakes region) | Hot humid coastal lowland (along Indian Ocean) | Wet rift-valley lakeshore (Lake Tanganyika and Lake Nyasa) |
| Sampling points (n) | 65 | 62 | 114 | 102 | 47 | 52 |
| Districts (modal stratum) | Igunga, Manyoni, Singida Urban | Babati, Bariadi, Magu, Tanganyika | Kilosa, Moshi Urban, Mpwapwa, Ruangwa, Tandahimba, Tunduru | Missenyi, Muleba, Ngara, Sengerema | Bagamoyo, Kilwa, Muheza, Rufiji | Kigoma Urban, Ludewa, Nkasi |
| ***Climate and topography*** | | | | | | |
| Elevation (m) | 1,069 (1,046–1,483) | 1,227 (1,136–1,336) | 504 (455–580) | 1,180 (1,150–1,387) | 20 (9–42) | 759 (483–770) |
| Annual mean humidity (%) | 55.6 (51.8–55.6) | 56.3 (56.2–57.5) | 58.7 (58.3–59.7) | 60.8 (58.7–62.6) | 64.0 (62.7–64.3) | 62.0 (57.1–62.3) |
| Annual mean temperature (°C) | 23.0 (20.8–24.6) | 22.5 (20.5–23.0) | 23.5 (23.5–24.2) | 20.8 (20.6–21.4) | 25.6 (25.6–26.0) | 24.5 (24.5–25.0) |
| Annual precipitation (mm) | 673 (645–690) | 864 (834–940) | 903 (858–976) | 1,190 (1,152–1,220) | 1,112 (1,081–1,122) | 1,547 (1,118–1,576) |
| Mean diurnal range (°C) | 10.8 (10.5–11.9) | 10.5 (10.0–10.6) | 9.7 (9.6–9.8) | 10.0 (9.4–10.4) | 4.8 (4.4–6.6) | 4.7 (4.4–4.8) |
| Temperature seasonality | 108.8 (96.9–139.0) | 108.4 (64.4–163.2) | 167.8 (163.0–169.4) | 30.8 (28.5–56.0) | 106.2 (105.1–122.0) | 79.0 (50.9–106.2) |
| Precipitation seasonality (CV) | 104.0 (91.8–108.6) | 81.7 (69.8–91.4) | 94.4 (80.9–99.5) | 54.6 (42.6–60.0) | 73.7 (73.6–74.2) | 85.9 (70.5–86.4) |
| Aridity index | 0.41 (0.38–0.42) | 0.55 (0.53–0.60) | 0.57 (0.53–0.61) | 0.82 (0.79–0.84) | 0.99 (0.77–1.01) | 1.35 (1.00–1.40) |
| Mean moisture index | −101.9 (−104.4 to −101.6) | −78.6 (−82.5 to −75.8) | −73.3 (−74.0 to −60.8) | −29.8 (−40.9 to −25.6) | −56.9 (−59.5 to −53.1) | −11.5 (−35.4 to −4.8) |
| ***Land cover (proportion)*** | | | | | | |
| Tree cover | 0.01 (0.00–0.04) | 0.04 (0.00–0.15) | 0.17 (0.09–0.49) | 0.04 (0.02–0.06) | 0.58 (0.38–0.64) | 0.09 (0.08–0.24) |
| Grassland cover | 0.14 (0.13–0.63) | 0.02 (0.01–0.03) | 0.09 (0.09–0.22) | 0.35 (0.17–0.50) | 0.18 (0.16–0.29) | 0.10 (0.04–0.14) |
| Shrub cover | 0.04 (0.03–0.10) | 0.10 (0.01–0.15) | 0.28 (0.24–0.39) | 0.23 (0.18–0.44) | 0.17 (0.12–0.22) | 0.01 (0.01–0.13) |
| Cropland cover | 0.29 (0.28–0.35) | 0.67 (0.41–0.89) | 0.10 (0.06–0.14) | 0.20 (0.14–0.42) | 0.00 (0.00–0.00) | 0.14 (0.09–0.31) |
| Built-up cover | 0.04 (0.03–0.31) | 0.00 (0.00–0.03) | 0.04 (0.01–0.20) | 0.00 (0.00–0.01) | 0.00 (0.00–0.00) | 0.15 (0.07–0.28) |
| Bare-ground cover | 0.07 (0.06–0.07) | 0.01 (0.01–0.05) | 0.05 (0.02–0.08) | 0.01 (0.00–0.02) | 0.00 (0.00–0.01) | 0.06 (0.05–0.47) |
| ***Resampling stability (cluster Jaccard)*** | | | | | | |
| Sampling bootstrap | 0.995 | 0.990 | 0.988 | 0.995 | 0.951 | 0.962 |

Note: Values are medians (Q1–Q3) across the sampling points assigned to each stratum; ranges spanning negative values use “to”. Temperature seasonality, precipitation seasonality (coefficient of variation of monthly precipitation) and composite indices retain their source raster scales. Each district is listed under the modal stratum of its sampling points; stratum summaries include all points assigned to the stratum. Strata were defined by k-means clustering of the 442 sampling points on the first two principal components (52.0% of variation) of 15 standardised environmental predictors: six climatic variables, elevation, aridity index, mean moisture index and six land-cover proportions. Under sampling-point resampling, the six-stratum solution met both validation criteria: prediction strength was 0.844 and all Jaccard stability values were ≥0.75.

### Table S3 Observed taxon diversity and dominance in the 24 sampled districts

| District | Catch (n) | S | $H'$ | $J'$ | d | Dominant taxon |
| --- | --- | --- | --- | --- | --- | --- |
| Babati | 571 | 6 | 0.61 | 0.34 | 0.81 | *An. pharoensis* |
| Bagamoyo | 104 | 7 | 0.95 | 0.49 | 0.72 | *An. arabiensis* |
| Bariadi | 29 | 3 | 0.50 | 0.45 | 0.86 | *An. arabiensis* |
| Igunga | 395 | 5 | 0.91 | 0.56 | 0.56 | *An. arabiensis* |
| Kigoma Urban | 396 | 5 | 1.08 | 0.67 | 0.65 | *An. coustani* s.l. |
| Kilosa | 1,173 | 11 | 1.37 | 0.57 | 0.43 | *An. arabiensis* |
| Kilwa | 102 | 4 | 0.95 | 0.69 | 0.68 | *An. funestus* s.s. |
| Ludewa | 207 | 12 | 2.00 | 0.81 | 0.23 | *An. funestus* s.s. |
| Magu | 70 | 4 | 0.73 | 0.53 | 0.73 | *An. funestus* s.s. |
| Manyoni | 757 | 7 | 0.93 | 0.48 | 0.73 | *An. arabiensis* |
| Missenyi | 256 | 7 | 1.03 | 0.53 | 0.66 | *An. funestus* s.s. |
| Moshi Urban | 3 | 1 | 0.00 | — | 1.00 | *An. arabiensis* |
| Mpwapwa | 127 | 5 | 0.62 | 0.38 | 0.84 | *An. arabiensis* |
| Muheza | 9 | 3 | 1.00 | 0.91 | 0.56 | *An. gambiae* s.s. |
| Muleba | 68 | 6 | 1.72 | 0.96 | 0.25 | *An. squamosus* |
| Ngara | 130 | 7 | 1.59 | 0.82 | 0.28 | *An. funestus* s.s. and *An. coustani* s.l. |
| Nkasi | 306 | 7 | 1.23 | 0.63 | 0.57 | *An. arabiensis* |
| Ruangwa | 41 | 4 | 0.86 | 0.62 | 0.73 | *An. arabiensis* |
| Rufiji | 126 | 3 | 0.19 | 0.17 | 0.96 | *An. arabiensis* |
| Sengerema | 1,531 | 6 | 1.24 | 0.69 | 0.43 | *An. pharoensis* |
| Singida Urban | 132 | 3 | 0.52 | 0.48 | 0.85 | *An. arabiensis* |
| Tandahimba | 24 | 5 | 0.79 | 0.49 | 0.79 | *An. gambiae* s.s. |
| Tanganyika | 77 | 4 | 0.30 | 0.22 | 0.94 | *An. arabiensis* |
| Tunduru | 946 | 9 | 0.78 | 0.36 | 0.80 | *An. arabiensis* |

Note. S, observed taxon richness; $H'$, Shannon diversity (natural logarithm); $J'$, Pielou evenness ($H'/\ln S$), undefined when $S = 1$ (—); d, Berger–Parker dominance, the proportion of the catch belonging to the most abundant taxon. Each district is represented by one sampled village and its sampling points. Total catch = 7,580 mosquitoes from 442 sampling points. Across districts, S ranged from 1 to 12 (median 5; mean 5.58) and $H'$ from 0 to 2.00 (median 0.92; mean 0.91); among districts with $S > 1$, $J'$ ranged from 0.17 to 0.96 (median 0.53; mean 0.56).

#### Table S4 Village-blocked cross-validated predictive performance of the HMSC occurrence model for the 11 modelled taxa

| Taxon | AUC (environment-only model) | AUC (full model) |
| --- | --- | --- |
| *An. arabiensis* | 0.72 | 0.73 |
| *An. pharoensis* | 0.65 | 0.64 |
| *An. funestus* s.s. | 0.52 | 0.41 |
| *An. squamosus* | 0.79 | 0.81 |
| *An. coustani* s.l. | 0.68 | 0.67 |
| *An. gambiae* s.s. | 0.63 | 0.61 |
| *An. rivulorum* | 0.53 | 0.39 |
| *An. ziemanni* | 0.59 | 0.58 |
| *An. quadriannulatus* | 0.81 | 0.78 |
| *An. leesoni* | 0.54 | 0.47 |
| *An. marshallii* s.l. | 0.65 | 0.66 |
| **Mean across taxa** | 0.65 | 0.61 |

Note. AUC, area under the receiver operating characteristic curve for occurrence, from five-fold cross-validation in which whole villages were held out, so that all sampling points of a village fell in the same fold. AUC = 0.5 indicates no discrimination; values below 0.5 indicate poorer-than-random discrimination of held-out villages. Means are unweighted across the 11 taxa. HMSC, Hierarchical Modelling of Species Communities.
